# Convergent Neuromodulatory Signalling Through the α3 Na+/K+-ATPase Stabilises Motor Network Activity

**DOI:** 10.64898/2026.12.14.773881

**Authors:** Struan Nisbet, Michael Haverstock, Matthew J. Broadhead, Simon A. Sharples, Gareth B. Miles

## Abstract

Motor networks of the spinal cord are sensitive to neuromodulatory inputs which can fine tune and adapt motor output. Neuromodulators act via a range of membrane proteins, typically receptors and ion channels, to alter neuronal properties and firing. However, it is less clear if these neuromodulators also act upon other membrane proteins, such as the Sodium/Potassium pump, which has recently been shown to regulate neuronal firing and motor network output. The alpha-3 isoform of the alpha subunit of the Sodium/Potassium pump (α3 Na+/K+-ATPase), a protein linked to motor disorders such as dystonia, facilitates an ultra-slow after-hyperpolarisation (usAHP) that reduces neuronal firing likelihood within spinal motor circuits. We aimed to decipher whether α3 Na+/K+-ATPase is targeted by neuromodulators to regulate spinal interneuron activity and motor output of mammalian spinal motor circuits. We first investigated the distribution of the usAHP in anatomically mapped spinal interneurons, and found it is heterogeneously displayed across anatomical laminae of the lumbar spinal cord. We next assessed whether neuromodulators affect intraneuronal properties linked to α3 Na+/K+-ATPase activity. Dopaminergic and muscarinic activation both reduced post discharge hyperpolarisations in spinal interneurons. Finally, we assessed whether neuromodulation of rhythmic motor output recorded from the isolated spinal cord depends on α3 Na+/K+-ATPase function. Dopamine and muscarine both reduced the variability of motor network activity, and this was impeded by genetic reduction of α3 Na+/K+-ATPase function. These results indicate that the α3 Na+/K+ ATPase-dependent usAHP is targeted by neuromodulatory signalling mechanisms to stabilise motor network activity in the mammalian spinal cord.

**Key Points Summary:**

- The α3 Na+/K+-ATPase pump-mediated ultra slow after-hyperpolarisation is heterogeneously displayed in mammalian spinal cord interneurons despite diffuse ATP1A3 labelling.
- Dopaminergic and muscarinic signalling provide divergent forms of modulation that are dependent on the α3 Na+/K+-ATPase.
- Interactions between neuromodulatory signalling and the α3 Na+/K+-ATPase stabilise motor networks.
- Impaired neuromodulatory control of α3 Na+/K+-ATPase function within spinal motor circuits could contribute to the destabilisation of motor control in disorders such as dystonia.

## Introduction

Locomotion is generated by networks of interneurons (INs) and motoneurons (MNs) within the spinal cord, which together produce the rhythmic, coordinated muscle activity required for propulsion. This output must be adaptable to serve a variety of conditions and constantly changing environments. Neuromodulation contributes to the functional flexibility of spinal circuits by dynamically tuning the intrinsic and synaptic properties of spinal neurons, enabling state-dependent adjustments in motor output (Miles & Sillar, 2011; Nadim & Bucher, 2014). The nature and directionality of this neuromodulation can differ in a cell- and tissue-specific manner according to the presence of different receptor types and downstream signalling pathways (Marder, 2012). Neuromodulatory control of spinal motoneurons has been relatively well characterized (Heckman et al., 2009; Miles & Sillar, 2011; Sharples et al., 2014; Witts et al., 2014), however considerably less is known about how neuromodulators regulate spinal INs that produce the underlying locomotor rhythm and pattern.

Most studies investigating the mechanisms by which neuromodulators affect neuronal activity have focussed on the regulation of ion channels (Harris-Warrick, 2011; Heckman et al., 2009; Marder, 2012; Miles & Sillar, 2011). However, recent findings highlight the Sodium/Potassium pump (Na+/K+-ATPase) as a target by which neuromodulators can alter neuronal excitability and motor output (Hachoumi et al., 2022; Mohan et al., 2019, 2021; Picton et al., 2017; Sharples, 2017; Sharples et al., 2022, 2025; Sorrell, 2022; Zhang & Sillar, 2012). Although long regarded as a homeostatic housekeeper, the Na+/K+-ATPase is electrogenic: by exchanging three intracellular Na^+^ ions for two extracellular K^+^ ions it generates a net outward current that directly influences membrane potential (Attwell & Laughlin, 2001). It can therefore shape firing rather than merely supporting it. The α subunit contains Na^+^ and K^+^ binding sites and undergoes the conformational changes necessary for the pumping action. Different isoforms of the α subunit, with varying binding affinities for Na^+^ ions, exist within different tissues (Fedosova et al., 2022). Specifically, within neurons in the brain and spinal cord the α3 isoform has a lower affinity for Na^+^ compared to the α1 isoform. As a result, rather than operating tonically, α3 is largely quiescent at rest and is recruited when intracellular Na^+^ accumulates during high-frequency neuronal firing (Azarias et al., 2013). This hyperpolarizing influence of the α3 Na+/K+-ATPase, driven by Na^+^ influx during high-frequency neuronal firing, persists after activity ceases until intracellular Na^+^ returns to baseline. This results in a characteristic post-discharge hyperpolarization that persists for up to a minute, called the ultra-slow afterhyperpolarization (usAHP). The magnitude of the usAHP scales with preceding activity and thus allows recent history of neuronal activity to constrain future output, providing a cellular form of short-term motor memory (Angstadt & Friesen, 1991; Picton et al., 2017; Pulver & Griffith, 2010; Sharples, 2017; Zhang & Sillar, 2012).

Critically, this mechanism operates at the network as well as the cellular level, where it appears to act principally upon the *timing* of motor output. In the neonatal mouse spinal cord, Na+/K+-ATPase mediates activity-dependent changes in locomotor network output and regulates the frequency of the rhythm (Picton et al., 2017). The influence of Na+/K+-ATPase on locomotor output is also dependent upon the presence of dopamine, indicating that Na+/K+-ATPase does not act autonomously but that its influence is gated by neuromodulatory tone (Picton et al., 2017). These findings suggest that the contribution of the Na⁺/K⁺-ATPase pump to activity-dependent regulation of motor network timing may depend not only on its intrinsic actions but also on its neuromodulatory control. How neuromodulators engage the Na⁺/K⁺-ATPase pump in spinal INs to adjust locomotor frequency in the mammalian spinal cord remains unknown. Dopamine, for example, has been shown to enhance the usAHP in spinal MNs (Picton et al., 2017). But whether the same holds in INs — and whether other modulators converge on the same effector — has not been tested.

Here we address the neuromodulatory mechanisms associated with the α3 Na+/K+-ATPase-dependent usAHP in spinal cord INs. Using whole-cell recordings from lumbar INs of the neonatal mouse, we first map the distribution of the usAHP in spinal INs across spinal laminae and ask whether its heterogeneous display reflects an underlying spatial or electrophysiological logic. We then examine how dopaminergic and metabotropic cholinergic (muscarinic) signalling shapes post-discharge responses in these spinal INs. Finally, using an ATP1A3 mutant mouse with reduced α3 function, we test how impaired α3 Na+/K+-ATPase function impacts neuromodulatory signalling during rhythmic motor network output. The mutation these mice carry is identical to one that, in humans, leads to rapid-onset dystonia parkinsonism (RDP). We find that dopamine and muscarine act on distinct properties of the post-discharge response yet converge upon a common, α3-dependent stabilisation of network timing.

## Methods

### Ethical approval

All experiments were performed in accordance with the UK Animals (Scientific Procedures) Act 1986 under a home office project license and were approved by the Animal Welfare and Ethics Committee of the University of St Andrews. The authors confirm that they have read and complied with the animal ethics principles under which *The Journal of Physiology* operates (Grundy, 2015; O’Halloran, 2024). All animals were killed by cervical dislocation followed by decapitation, in accordance with Schedule 1 methods appropriate to the species, developmental stage and size of the animals used. Experiments and their reporting conform to the ARRIVE guidelines.

### Animals

Experiments were performed on neonatal (postnatal day (P)0–7) mice. The sex of the mice was not recorded. Wild-type animals were of the C57BL/6J background from an in-house colony originally supplied by Charles River. Mutant animals carried a heterozygous point mutation in *Atp1a3*, encoding the α3 subunit of the Na^+^/K^+^-ATPase. Homozygosity for this mutation is embryonically lethal; heterozygotes express normal and nonfunctional α3 protein in an approximately 50:50 ratio, resulting in an effective 50% reduction in α3 Na^+^/K^+^-ATPase function (Akkuratov et al., 2025). These animals are referred to throughout as ATP1A3 mutants. This mutant model is frequently compared against “wild types” throughout; for the purposes of such comparisons “wild types” refers to predominantly non-transgenic littermates along with some non-transgenic mice of the same C57BL/6J background that were not from this transgenic line.

Genotyping was performed using specific primers (F: CGTGAACTTCACCACCAGACAACCTT, R: GTGGAAGGGAGGAGTTGGAGGAGT) for the ATP1A3 mutation. Amplification was performed in a 20µl reaction volume consisting of 11.1µl distilled water (dH_2_O), 4µl 5X Phusion HF buffer, 0.5µl Phusion DNA polymerase, 1µl forward primer, 1µl reverse primer, 0.4µl dNTP, and 2µl of the DNA sample. This was performed in a T100 Thermal Cycler (Bio-Rad). The thermocycler was programmed for 98°C for initial denaturation followed by 30 cycles of 10s at 98°C for denaturation, 25s at 72°C for annealing and extension and 5min at 72°C for final extension. Following this samples were incubated with 0.5µl FastDigest MlsI and 2.3µl 10X FastDigest green buffer for 20mins at 37°C. All ingredients for the PCR master-mix and restriction step were acquired from ThermoFisher. PCR products were examined by electrophoresis at 156V for 20mins in a 1.5% (w/v) agarose gel in a 1X TBE buffer and 5µl addition of Redsafe nucleic acid staining solution (INtRON Biotechnology), with known mutant and wild type control samples for identification. Samples were then identified in UV light.

Animals were housed under a 12hr:12hr light-dark cycle with ad libitum access to food and water. A total of 51 wild type animals were used in the patch-clamp experiments, and a total of 26 wild type and 20 ATP1A3 mutant animals were used in the extracellular electrophysiology experiments. In addition, 3 wild-type animals were used in the immunohistochemistry experiments.

### Solutions

All solutions were prepared in dH_2_O and concentrations are given in mM unless otherwise stated. Recording artificial cerebrospinal fluid (aCSF) contained: 127 NaCl, 3 KCl, 1.25 NaH_2_PO_4_, 1 MgCl_2_, 2 CaCl_2_, 26 NaHCO_3_ and 10 glucose. Slicing aCSF for patch clamp experiments contained: 130 K-gluconate, 15 KCl, 0.05 EGTA, 20 HEPES, 25 glucose, 3 kynurenic acid, 2 Na-pyruvate, 3 myo-inositol and 1 Na-L-ascorbate, adjusted to pH 7.4 with NaOH. Recovery aCSF contained: 119 NaCl, 1.9 KCl, 1.2 NaH_2_PO_4_, 10 MgSO_4_, 1 CaCl_2_, 26 NaHCO_3_, 20 glucose and 1.5 kynurenic acid, with 3% dextran added on the day of the experiment. The patch pipette intracellular solution contained: 140 KMeSO_4_, 10 NaCl, 1 CaCl_2_,10 HEPES, 1 EGTA, 3 Mg-ATP and 2.5 sucrose, adjusted to pH 7.25 with KOH. Mg-GTP was prepared as a 45 mM stock and added to the intracellular solution on the day of the experiment to a final concentration of 0.4 mM. All extracellular solutions were equilibrated with 95% O_2_–5% CO_2_.

### Drugs

Strychnine (20 µm), picrotoxin (50 µm), dopamine (50 µm), and muscarine (10 µm) were obtained from Sigma-Aldrich (Poole, UK). Strychnine, picrotoxin and monensin were dissolved in ethanol; dopamine and muscarine were dissolved in distilled water. Concentrations given are final bath concentrations. Stock volumes were kept low (maximum 100 µl added to 100 ml aCSF) to minimise any effect of vehicle. When ethanol was used as vehicle the final concentration in the final bath was kept <0.1%. Drugs were prepared as separate aliquots and bath-applied at defined time points as described below.

### Isolated spinal cord preparation

For extracellular recordings from ventral roots, spinal cords were isolated from P0–7 wild-type and ATP1A3 mutant mice using methods similar to those described previously (Jiang et al., 1999). Animals were killed by cervical dislocation, decapitated and eviscerated, and the carcass was transferred to a dissection chamber containing recording aCSF at approximately 4°C equilibrated with 95% O_2_–5% CO_2_. The spinal cord was isolated between mid-thoracic and sacral segments, and the dorsal roots were trimmed.

### Spinal cord slice preparation

For whole-cell patch clamp recordings, spinal cords were isolated from P0-P7 mice as above, except that dissection was performed under semi-frozen (approximately 1-2°C) slicing aCSF equilibrated with 95% O_2_–5% CO_2_. Isolated cords were embedded in 1% agar prepared in slicing aCSF and immersed in semi-frozen slicing aCSF of the same composition. Transverse lumbar slices (300 µm) were cut using a vibrating microtome (VT1200; Leica, Nussloch, Germany). Slices were transferred to recovery solution equilibrated with 95% O_2_–5% CO_2_ at approximately 34°C for 30 min, then to recording aCSF at approximately 34°C, and allowed to return to room temperature over approximately one hour before transfer to the recording chamber.

In a subset of experiments in which recordings were made close to the motor pools, mice were injected intraperitoneally with Fluorogold (Fluorochrome, Denver, CO, USA; 0.04 mg/g body weight) 2 days prior to dissection in order to retrogradely label MNs and thereby allow them to be avoided (Leong & Ling, 1990; Miles et al., 2005). After injection mice were monitored for adverse reaction.

### Ventral root recordings

Isolated spinal cords were pinned ventral surface upwards in a recording chamber and continuously superfused with recording aCSF equilibrated with 95% O_2_–5% CO_2_ at approximately 10 ml min^−1^ and maintained at 27°C. Plastic suction electrodes were attached to the second or fifth lumbar ventral roots. Disinhibited rhythmic bursting was elicited by bath application of picrotoxin (50 µm) and strychnine (20 µm) (Bracci et al., 1996) and allowed to stabilise for 45 min. Dopamine (50 µm) or muscarine (10 µm) were then bath-applied for 30 min, followed by washout with recording aCSF containing picrotoxin and strychnine alone. Signals were amplified and band-pass filtered (10–1000 Hz; Differential AC Amplifier 1700, A-M Systems, Sequim, WA, USA), digitised at 3 kHz using a Digidata 1440A interface and acquired using Axoscope software (Molecular Devices, Sunnyvale, CA, USA).

### Whole-cell patch clamp recordings

Slices were placed in a recording chamber continuously perfused with recording aCSF (approximately 2 ml min^−1^) equilibrated with 95% O_2_–5% CO_2_ at room temperature (20-24°C). Whole-cell recordings were made from spinal cord INs, visualised using differential interference contrast microscopy. INs were identified as small-diameter cells located away from the motor pools or, where recordings were made close to the motor pools, by the absence of Fluorogold labelling. INs could not be reliably assigned to distinct subpopulations on the basis of location or passive properties. Patch electrodes were pulled from borosilicate glass to a resistance of 3.5–7 MΩ when filled with intracellular solution, and a seal resistance greater than 1 GΩ was obtained before rupturing the membrane patch. Signals were amplified and filtered using a Multiclamp 700B amplifier and digitised at 10 kHz using a Digidata 1440A interface with pClamp software (all Molecular Devices).

Cells were accepted for analysis only if the resting membrane potential was more negative than −45 mV. Recordings were made in current clamp with bias current applied to hold the membrane potential at −60 mV, ensuring a consistent starting potential across cells. Multiple cells were recorded from a single slice for experiments characterizing intrinsic properties; in experiments involving bath application of neuromodulators, only one cell was recorded per slice. The 50 INs in the mapping dataset, and the 27 cells used in the modulator dataset were obtained from across 51 animals in total.

Passive properties, including input resistance, membrane time constant (tau), and capacitance were determined from five successive 1 s hyperpolarising current steps beginning at −10 pA and incrementing by −10 pA. The membrane time constant was measured as the time taken for a low-amplitude hyperpolarising step to produce 0.66× the steady-state voltage change. Capacitance was calculated by taking the ratio between the membrane time constant and input resistance (tau/Rin=C) as in previous studies (Sharples & Miles, 2021). Rheobase, defined as the lowest current that reliably evoked an action potential on three consecutive trials, was determined using short (10 ms) depolarising current pulses beginning at 20 pA and incrementing by 5 pA. Single action potential parameters were then measured using 10 ms pulses 10-15 pA above rheobase. Post-discharge polarisations (PDPs), including the usAHP, were evoked by a 10 s train of suprathreshold current pulses delivered at 20 Hz at twice rheobase, with the membrane potential measured following the train. Cells were classified as displaying a usAHP if the post-train hyperpolarisation exceeded 5 mV and lasted longer than 10 s, in accordance with previously established criteria (Akkuratov et al., 2025; Picton et al., 2017; Zhang et al., 2015).

### Determination of cell location

The *x* and *y* coordinates of each recorded cell were logged using a motorised manipulator and LinLab software (Scientifica, Uckfield, UK), together with the coordinates of the central canal and of the maximal dorsal, ventral and lateral edges of the slice, allowing the position of each cell to be expressed in relative terms. Coordinates were corrected for rotation of the slice and of the microelectrode according to:

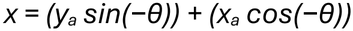

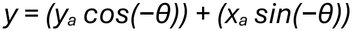

where *x_a_* and *y_a_* are the measured coordinates and θ is the angular error, calculated as θ = sin^−1^(*x_d_*/√(*x_d_*^2^ + *y_d_*^2^)), where *x_d_* and *y_d_* are the coordinates of the maximal dorsal point, which is assumed to lie in vertical alignment with the central canal. This correction assumes that the slice is oriented with the maximal dorsal point at positive coordinate values relative to the central canal and that recordings were obtained from the positive *x* side of the cord; where either condition was not met, a −1 multiplier was applied as appropriate. Cells were assigned to laminae on the basis of their corrected relative coordinates. Laminae were defined manually with the use of a standard anatomical atlas (Watson et al., 2009).

### Immunohistochemistry, Imaging, and Analysis

#### Tissue preparation

P5 C57BL/6J mice were deeply anaesthetised by intraperitoneal injection of pentobarbital (Euthatal; Merial Animal Health, Woking, UK) at 120 mg/kg bodyweight with confirmation of loss of pedal withdrawal reflex prior to transcardial perfusion over approximately 1 min with 10 ml Ca^2+^- and Mg^2+^-free 0.1 m phosphate-buffered saline (PBS), followed by 4% paraformaldehyde (PFA) in PBS. Spinal cords were dissected out and post-fixed in 4% PFA for 3 h at 4°C, then cryoprotected in 30% (w/v) sucrose in PBS for 2 days at 4°C. Cords were embedded in optimal cutting temperature compound (OCT) for 60 min at room temperature, then rapidly frozen and stored at −80°C. Transverse sections (20 µm thick) of lumbar spinal cord were cut on an NX50 cryostat (Epredia, Runcorn, UK) and mounted onto X-tra adhesive slides (Leica, Milton Keynes, UK).

### Immunolabelling

Sections were thawed and warmed to 37°C to promote tissue adhesion, and residual OCT was removed by washing in PBS. Sections were blocked and permeabilised for 2 h in 3% bovine serum albumin (BSA) with 0.2% Triton X-100 in PBS, then incubated overnight at 4°C in primary antibody solution (1.5% BSA, 0.1% Triton X-100 in PBS) containing mouse anti-ATP1A3 (1:500; Abcam, Cambridge, UK; ab2826) and guinea pig anti-NeuN (1:500; Millipore, Watford, UK; ABN90). Sections were washed five times in PBS over 1 h, incubated in secondary antibody solution containing donkey anti-mouse Alexa Fluor 555 (Invitrogen, Paisley, UK; A31570) and donkey anti-guinea pig Alexa Fluor 647 (Jackson ImmunoResearch, Ely, UK; 706-605-148) at a 1:500 dilution in 0.1% Triton X-100 in PBS for 1 h at room temperature (20-24°C), then washed a further five times in PBS over 1 h. Sections were incubated for 10 min with DAPI (1:5000 in dH_2_O; Sigma-Aldrich, Poole, UK), washed once in PBS, dried, and coverslipped using ProLong Glass hard-set mountant. Slides were cured overnight at room temperature in a closed opaque box before imaging. ATP1A3 labelling was confirmed and validated in previous publication (Sharples et al 2025)

### Confocal imaging

Images were acquired on an Andor BC43 benchtop confocal microscope (Oxford Instruments, Abingdon, UK) equipped with 405, 488, 561 and 638 nm illumination. Whole transverse sections were imaged as tiles at 60× magnification and assembled using Fusion software (Oxford Instruments), giving a final pixel size of 107 × 107 nm. Laser power, gain, exposure, and pinhole were held constant across all sections and imaging sessions.

### Image analysis

Analysis was performed in FIJI (Schindelin et al., 2012) using a custom macro. Regions of interest corresponding to individual spinal laminae were drawn manually with the use of a standard anatomical atlas (Watson et al, 2009) and with the experimenter blind to the ATP1A3 labelling. NeuN immunoreactivity was thresholded using the default FIJI algorithm and verified manually to generate masks of neuronal somata, and the presence of a nucleus within each mask was confirmed using the DAPI signal. Mean ATP1A3 fluorescence intensity was measured within these somatic masks. To isolate the perisomatic membrane compartment, a second mask was generated by dilating the somatic mask through two iterations of the FIJI dilate function and subtracting the original mask, yielding an outline of the somatic membrane; mean ATP1A3 intensity was then measured within this compartment. Mean intensities for membrane compartments within laminae or whole lamina intensity were found across 3 images, across *n*=3 animals for 9 images total.

### Electrophysiology Data Analysis

Extracellular ventral root recordings were analysed offline using DataView software (courtesy of Dr W. J. Heitler, University of St Andrews). Raw traces were de-meaned, rectified and smoothed using a moving average with a 66 ms time constant. Bursts were detected by thresholding the processed trace with a minimum off time of 1000 ms and were verified manually. Burst duration, inter-burst interval and cycle period were extracted for each burst. Analysis windows were defined as periods of stable rhythmic activity once a steady-state modulator effect had been reached, taken 15 min after the start of drug wash-in. The coefficient of variation (CV) of each timing parameter was calculated for each analysis window as the standard deviation divided by the mean Whole-cell recordings were analysed using Clampfit (Molecular Devices). Action potential parameters were derived from 10 representative spikes per cell and averaged. PDP amplitude and duration were measured from the membrane potential following the 20 Hz stimulus train.

### Experimental design and statistical analysis

Statistical analyses were performed in GraphPad Prism (v10.4.2; GraphPad Software, Boston, MA, USA). For ventral root experiments, *n* refers to the number of spinal cord preparations, each obtained from a separate animal. For whole-cell recordings, *n* refers to the number of cells recorded from. For cellular data sets: mapping (n = 50 cells), dopamine (n = 18), muscarine (n = 9) for ventral root recording data sets: wild type with dopamine n=16, ATP1A3 mutant with dopamine n=10, wild type with muscarine n=10, ATP1A3 mutant with muscarine n=10. Sample sizes were based on previous studies of similar design (Acton et al., 2018; Picton et al., 2017).

Data were assessed for normality using the Shapiro–Wilk test. Comparisons of single-cell properties between independent groups were made using unpaired Student’s *t* tests or Mann–Whitney tests as appropriate to the distribution of the data. Paired comparisons, such as those assessing the effect of neuromodulator application on post-discharge responses within the same cell, were made using paired *t* tests or Wilcoxon matched-pairs signed rank tests as appropriate. The proportion of INs displaying a usAHP across laminae was compared using a χ^2^ test. Rhythmic timing parameters and their coefficients of variation were compared using mixed-effects two-way ANOVA with Tukey’s multiple comparisons, with drug condition (baseline, modulator, washout) and genotype (WTs and ATP1A3 mutants) as factors using Geisser-Greenhouse correction for difference variability.

ATP1A3 fluorescence intensity was compared between laminae using Kruskal–Wallis tests with Dunn’s multiple comparisons, performed separately for the whole-soma, the perisomatic membrane compartments, and the proportion of cells with higher intensity than the average for the slice. For these comparisons *n* refers to the number of animals used (3), and 6 laminar groups were compared.

Exact *P* values are reported throughout, and the α level was set at 0.05. Data are presented in the text as mean ± standard deviation. Error bars on graphs represent standard error of mean with individual data points shown and box plots are presented as Tukey box plots. No data were excluded from analysis other than patch clamp-recorded cells failing the resting membrane potential criterion described above. 14 cells were excluded on this basis and are not counted in previously stated n values.

## RESULTS

### The usAHP is heterogeneously distributed in interneurons across spinal laminae

The rhythm and pattern of locomotor output are determined largely by INs of the ventral spinal cord. Previous work has shown that the usAHP is displayed by only a subset of spinal neurons (Picton et al., 2017), but the logic underlying this heterogeneity is unknown.

Whole-cell patch clamp recordings were made from INs in lumbar spinal cord sections from neonatal (P0–7) mice. Cells were stimulated with a prolonged high-frequency train (20 Hz at 2× rheobase) and the response following the train was measured. Following established criteria (Akkuratov et al., 2025; Picton et al., 2017; Zhang et al., 2015), cells showing a hyperpolarisation greater than 5 mV lasting more than 10 s were classified as displaying the usAHP (Fig. 1A). The position of each cell was recorded relative to the central canal, together with the outer limits of the slice, allowing relative laminar position to be determined (Fig. 1B). In total, 50 INs were recorded. As the focus of study was on motor control circuits, the majority of the recordings took place within the ventral horn (laminae VI, VII, and X), although some recordings were performed within dorsal laminae. We hypothesized that spatially segregated populations of usAHP displaying cells may arise and, given that rhythm-generating INs are concentrated in laminae VII–X, usAHP-expressing cells would be enriched in these regions.

**Figure 1.**
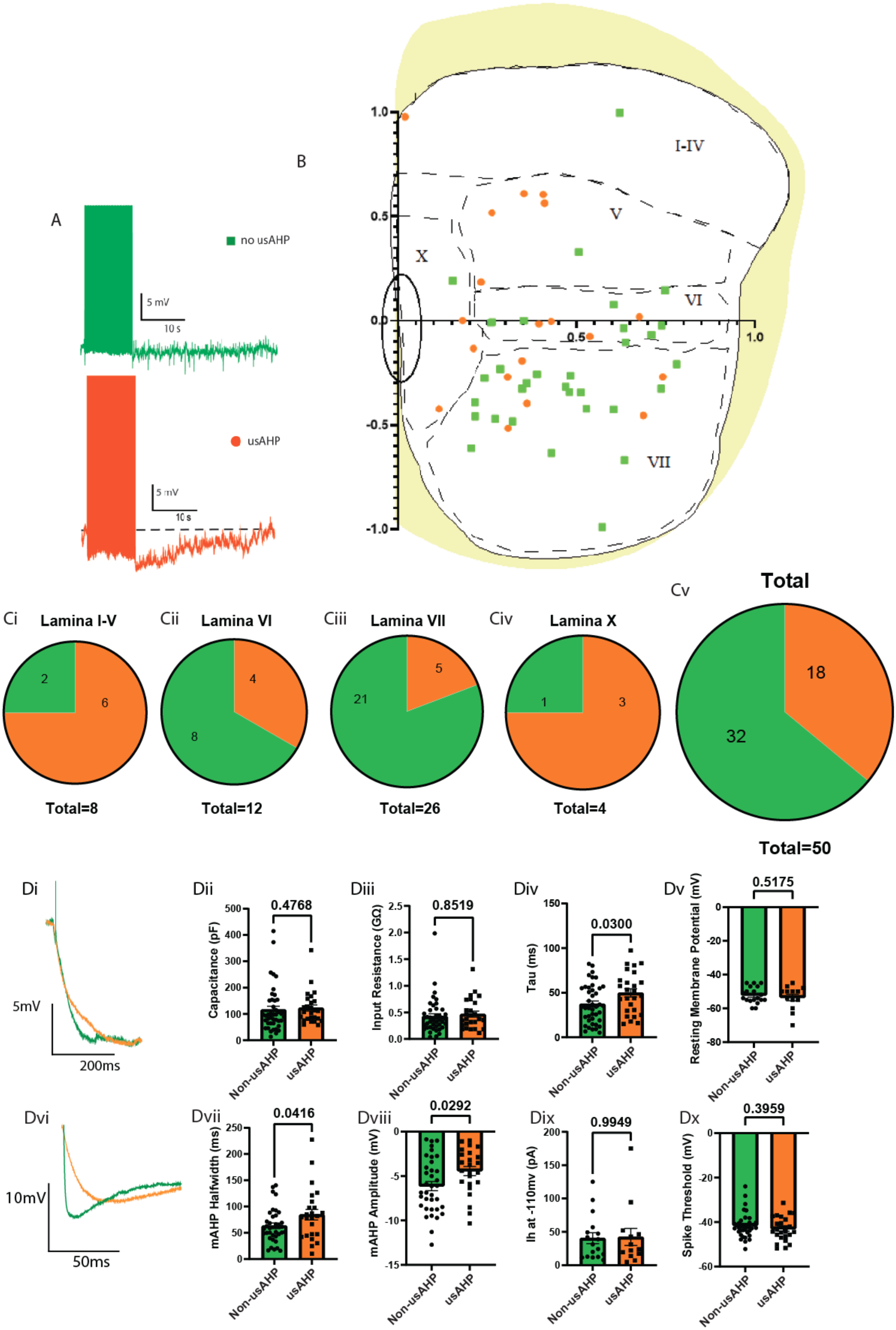
Heterogeneous distribution of usAHP in interneurons across spinal laminae with minimal correlation with other electrophysiological properties. A) IN responses to high frequency stimulus (20Hz, 10s) were recorded with post-discharge polarisations (PDP) characterised as either usAHP (orange) defined by a >5mV, >10s hyperpolarisation; or no-usAHP if the cell showed any other response (green). B) The X,Y coordinates of these responses were recorded and mapped onto axes normalised to the maximum lateral extent of the slice (X) and the maximum ventral and dorsal points of the slice (Y) with the central canal as the origin. C) This mapping of IN PDP response is then compared as a proportion within Rexed laminae (Ci laminae I-V, Cii lamina VI, Ciii lamina VII, Civ lamina X) and as a total overall proportion (Cv) (comparison via Chi Squared test). D) Comparisons of other electrophysiological properties and responses of INs that either do or do not display the usAHP (either unpaired t-test or Kolmogorov-Smirnov depending on result of normality testing). Di) Example trace of the response to −10pA hyperpolarising step. Dii) Comparison of measured cell capacitance. Diii) Comparison of input resistance. Div) Comparison of the time constant for voltage change (Tau) measured by hyperpolarising step. Dv) Comparison of resting membrane potential. Dvi) Example trace of the mAHP response Dvii) Comparison of mAHP halfwidth. Dviii) Comparison of mAHP amplitude. Dix) comparison of I_h_ at −110mV hyperpolarising step Dx) Comparison of spike threshold.

INs displaying a usAHP were found in all laminae, but their proportion differed significantly between laminae (χ² test, *P* = 0.011), indicating anatomical heterogeneity. Contrary to our hypothesis, the usAHP was least prevalent in lamina VII, where it appeared in only 19% of INs (5/26) (Fig. 1Ciii). It was most prevalent in INs of the dorsal laminae I–V (75%; Fig. 1Ci) and in lamina X (75%; Fig. 1Civ). Across the full sample, approximately one third of INs displayed the usAHP (18/50; Fig. 1Cv). The presence of the usAHP is therefore somewhat spatially organised, but not in the manner predicted from the distribution of putative rhythm-generating populations: the ventral region most commonly associated with rhythm generation contained the fewest usAHP-expressing cells.

We next asked whether intrinsic physiological properties could predict whether a cell displayed the usAHP. Passive properties were largely indistinguishable between neurons with and without usAHPs: there was no significant difference in capacitance (*P* = 0.4768; Fig. 1Dii), input resistance (*P* = 0.8519; Fig. 1Diii), or resting membrane potential (*P* = 0.5175; Fig. 1Dv). Cells displaying the usAHP did, however, have a significantly longer membrane time constant (*P* = 0.030; Fig. 1Div), measured as the time taken for a low-amplitude hyperpolarising current step to produce 0.66× the steady-state voltage change. Examination of the medium afterhyperpolarisation (mAHP; Fig. 1Dvi) showed that usAHP-expressing cells also had significantly prolonged mAHPs (*P* = 0.0416; Fig. 1Dvii) of reduced amplitude (*P* = 0.0292; Fig. 1Dviii). Spike threshold did not differ between cells with and without usAHPs (*P* = 0.3959; Fig. 1Dx).

In the *Xenopus* tadpole, the hyperpolarisation-activated inward current (I_h_) can mask the usAHP in spinal INs, such that its pharmacological blockade unmasks pump-mediated hyperpolarisations (Picton et al., 2018; Zhang et al., 2015). We therefore asked whether differences in I_h_ could account for the heterogeneous display of the usAHP in the mouse. The magnitude of I_h_ measured from hyperpolarizing steps to −110mV was not significantly different between cells grouped by the presence or absence of usAHPs (*P* = 0.9949; Fig. 1Dix). Differences in I_h_ therefore do not appear to explain the heterogeneous display of the usAHP across INs.

Taken together, these data show that INs displaying the usAHP share only a small number of distinguishing electrophysiological features — prolonged, flatter mAHPs and a longer membrane time constant — while most basic biophysical properties are independent of the presence of the usAHP. This suggests that α3 Na^+^/K^+^-ATPase-mediated currents operate largely independently of the properties that otherwise define intrinsic IN excitability.

### The α3 protein is broadly expressed and unlikely to account for the heterogeneous display of the usAHP

The usAHP is mediated by the α3 subunit of the Na^+^/K^+^-ATPase, encoded by *Atp1a3* (Akkuratov et al., 2025; Picton et al., 2017; Zhang & Sillar, 2012). If the heterogeneous display of the usAHP across laminae reflected a correspondingly heterogeneous distribution of the pump itself, α3 expression would be expected to mirror the spatial pattern described above. We tested this hypothesis using immunohistochemical labelling for ATP1A3 in transverse sections of neonatal mouse lumbar spinal cord, combined with labelling for the neuronal marker NeuN and the nuclear stain DAPI, allowing expression to be assessed specifically within neurons across laminae (Fig. 2A).

**Figure 2.**
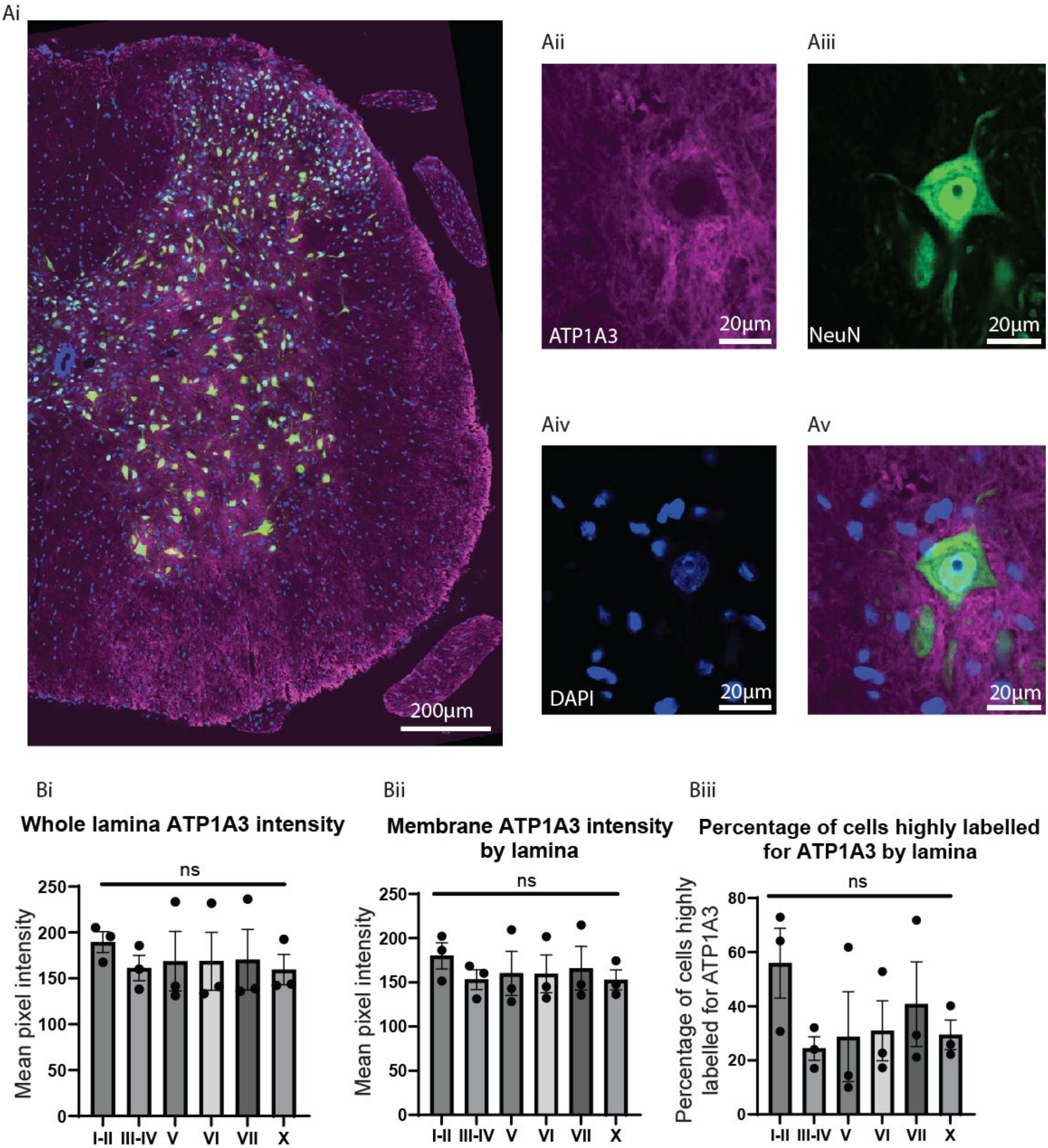
Immunohistochemical labelling of ATP1A3 reveals diffuse expression with no lamina specific differences. **A)** Immunohistochemical labelling in transverse slices of neonatal mouse spinal cord for; **Ai)** Merged example of the label across one half of the transverse slice, **Aii)** ATP1A3, **Aiii)** NeuN, **Aiv)** DAPI, **Av**) Merged example highlighting one cell. **Bi**) Mean intensity of the ATP1A3 labelling in each lamina, **Bii**) mean membrane intensity of ATP1A3 in neurons in each lamina, **Biii)** The percentage of cells in each lamina with greater than mean average ATP1A3 labelling intensity.

ATP1A3 immunoreactivity was diffuse throughout the spinal cord and present in every lamina (Fig. 2Ai, Av). Labelling was stronger in grey matter than in the surrounding white matter. Within neurons, immunoreactivity was low within cell bodies and nuclei and higher in the immediately surrounding perisomatic region (Fig. 2Aii), consistent with ATP1A3 being part of the membrane-bound Na^+^/K^+^-ATPase complex.

To broadly determine regional diversity in ATP1A3 expression between spinal cord laminae, the mean intensity of ATP1A3 labelling was measured within each delineated subregion from spinal cord sections across n=3 animals. As we were investigating ATP1A3 expression within IN circuitry, laminae VIII and IX (where MNs predominate) were excluded from analyses. There was no statistically significant difference in overall ATP1A3 labelling intensity between laminae (Fig. 2Bi; *H(5)* = 2.099, *P* = 0.8352, Kruskal–Wallis test). Considering α3 is expressed predominantly at neuronal membranes, we therefore restricted intensity measurement to the perisomatic membrane compartment of NeuN-labelled neurons (see Methods). Mean membrane ATP1A3 intensity likewise did not differ significantly between laminae (Fig. 2Bii; *H(5)* = 2.123, *P* = 0.8319, Kruskal–Wallis test). To further quantify the expression profile of ATP1A3 we examined the percentage of cells within each lamina that demonstrated a higher membrane ATP1A3 intensity than the mean for the entire spinal cord section. However, there was no significant difference in the proportion of high-ATP1A3 expressing cells between laminae (Fig. 2Biii; *H(5)* = 5.117, *P =* 0.4018).

The α3 protein is therefore expressed broadly across neurons of the neonatal lumbar spinal cord, without any clear correlation with the heterogeneous laminar distribution of the usAHP. Therefore, differences in α3 protein expression, as resolved by immunofluorescence and microscopy, may not directly account for the spatial heterogeneity of the usAHP. This implies that whether a neuron displays a usAHP is determined not by whether it possesses α3-containing pumps, but by additional factors governing the pump’s recruitment.

### Dopaminergic and muscarinic modulation differentially shape post-discharge responses in spinal interneurons

The usAHP is a dynamic property, and its presence in only a minority of INs under baseline conditions may reflect the absence of modulatory tone in the isolated spinal cord slice. Since dopamine enhances the usAHP in spinal MNs (Picton et al., 2017), we reasoned that studying the usAHP in an unmodulated state may underestimate its prevalence and impact. Additionally, muscarinic modulation has been demonstrated to impact the usAHP in mammalian neural networks, although this has not been studied in mammalian motor systems (Mohan et al., 2019, 2021). We therefore hypothesized that dopaminergic or muscarinic signalling may modulate the usAHP in INs.

Neurons vary in their response to high-frequency firing, with post-firing trajectories of their membrane potential including afterdepolarisations, flat responses, brief AHPs, or usAHPs. The observed post-discharge response of a neuron reflects the net summation of various currents, such that the presence of a usAHP may be masked by opposing depolarising currents (Picton et al., 2018; Zhang et al., 2015). We therefore grouped all responses as post-discharge polarisations (PDPs) for analysis of modulator effects. INs in lamina VII were stimulated with high-frequency trains of short depolarizing stimuli (20 Hz at 2× rheobase) which generated consistent firing rates before and after bath application of dopamine (50 µM) or muscarine (10 µM).

Dopamine significantly reduced PDP duration (P = 0.0059, n = 18; Fig. 3Ci), with no significant effect on amplitude (P = 0.6705; Fig. 3Cii), yielding shorter responses of comparable amplitude to baseline conditions (Fig. 3A). In contrast, muscarine had no effect on PDP duration (P = 0.4961, n = 9; Fig. 3Di) while amplitude was significantly reduced (P = 0.0041; Fig. 3Dii), producing flatter responses returning gradually to baseline (Fig. 3B).

**Figure 3.**
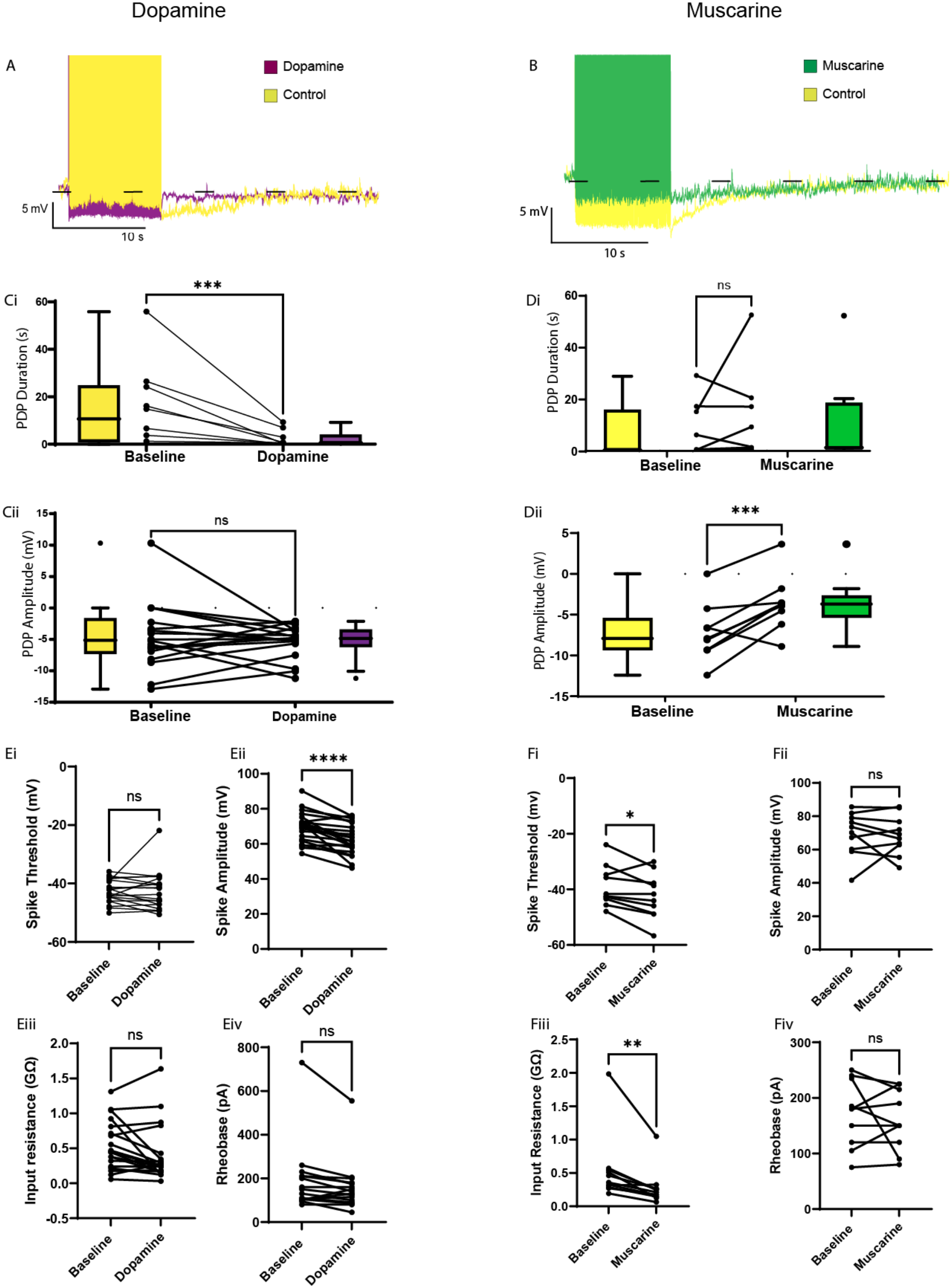
Muscarinic or dopaminergic modulation of spinal interneurons reduces PDPs through divergent effects. **A)** Example trace of a spinal IN before (yellow) and after (purple) the addition of dopamine demonstrating a prolonged PDP with dopamine induced reduction in duration. **B)** Example trace of a spinal IN before (yellow) and after (green) the addition of muscarine demonstrating a prolonged PDP with muscarine induced reduction in amplitude. **Ci)** Effect of dopamine on PDP duration in spinal INs (Wilcoxon test n=18). **Cii)** Effect of dopamine on PDP amplitude (Wilcoxon test n=18). **Di)** Effect of muscarine on PDP duration (Wilcoxon test n=9). **Dii)** Effect of muscarine on PDP amplitude (Wilcoxon test n=9). **E)** The effect of the addition of dopamine to basic spiking and passive properties (Wilcoxon or paired t-test dependent on normality testing n=18): **Ei)** spike threshold, **Eii)** spike amplitude, **Eiii)** input resistance, **Eiv)** rheobase. **F)** The effect of the addition of muscarine to basic spiking and passive properties (Wilcoxon or paired t-test dependent on normality testing n=10): **Fi)** spike threshold, **Fii)** spike amplitude, **Fiii)** input resistance, **Fiv)** rheobase.

Basic excitability properties were measured in the same cells to determine whether these effects were accompanied by broader changes in membrane properties with the addition of dopamine (Fig. 3E) or muscarine (Fig. 3F). Muscarine significantly reduced spike threshold (P = 0.0263; Fig. 3Fi) and input resistance (P = 0.002; Fig. 3Fiii), without affecting spike amplitude (P = 0.8121; Fig. 3Fii) or rheobase (P = 0.4833; Fig. 3Fiv). Dopamine, by contrast, had no significant effect on spike threshold (P = 0.498; Fig. 3Ei), input resistance (P = 0.0958; Fig. 3Eiii) or rheobase (P = 0.4846; Fig. 3Eiv), but significantly reduced spike amplitude (P < 0.0001; Fig. 3Eii).

Together our data show that dopamine and muscarine act on distinct parameters of the post-discharge response. Dopamine reduces the duration of the PDP, the temporal feature most characteristic of pump-mediated currents. Muscarine reduces the amplitude of the PDP, whilst also reducing input resistance, consistent with a shunting action. Both neuromodulators therefore reduce post-discharge hyperpolarisation, but by different means, suggesting that they may influence the α3 Na+/K+-ATPase-dependent usAHP via different mechanisms.

### Dopamine stabilises disinhibited rhythmic motor output via an α3 Na+/K+-ATPase-dependent mechanism

Given that dopamine enhances the usAHP in MNs but, as shown above, reduces the usAHP in INs, we next asked what consequences this modulation has for rhythmic motor network output. Recordings were made from ventral roots of isolated spinal cord preparations (Fig. 4A). To assess modulator effects in the absence of the exogenous neurochemicals typically required to evoke locomotor activity (dopamine, serotonin and NMDA), rhythmic activity was elicited by blocking inhibitory transmission with picrotoxin and strychnine. Disinhibited rhythms were recorded during a baseline period, during bath application of a modulator, and during washout. Spinal cords were obtained from wild-type and ATP1A3 mutant mice heterozygous for a point mutation producing an approximately 50% reduction in α3 function (Akkuratov et al., 2025). The cycle period of the evoked rhythmic activity was measured, alongside its component parts, burst duration and inter-burst interval (Fig. 4B).

**Figure 4.**
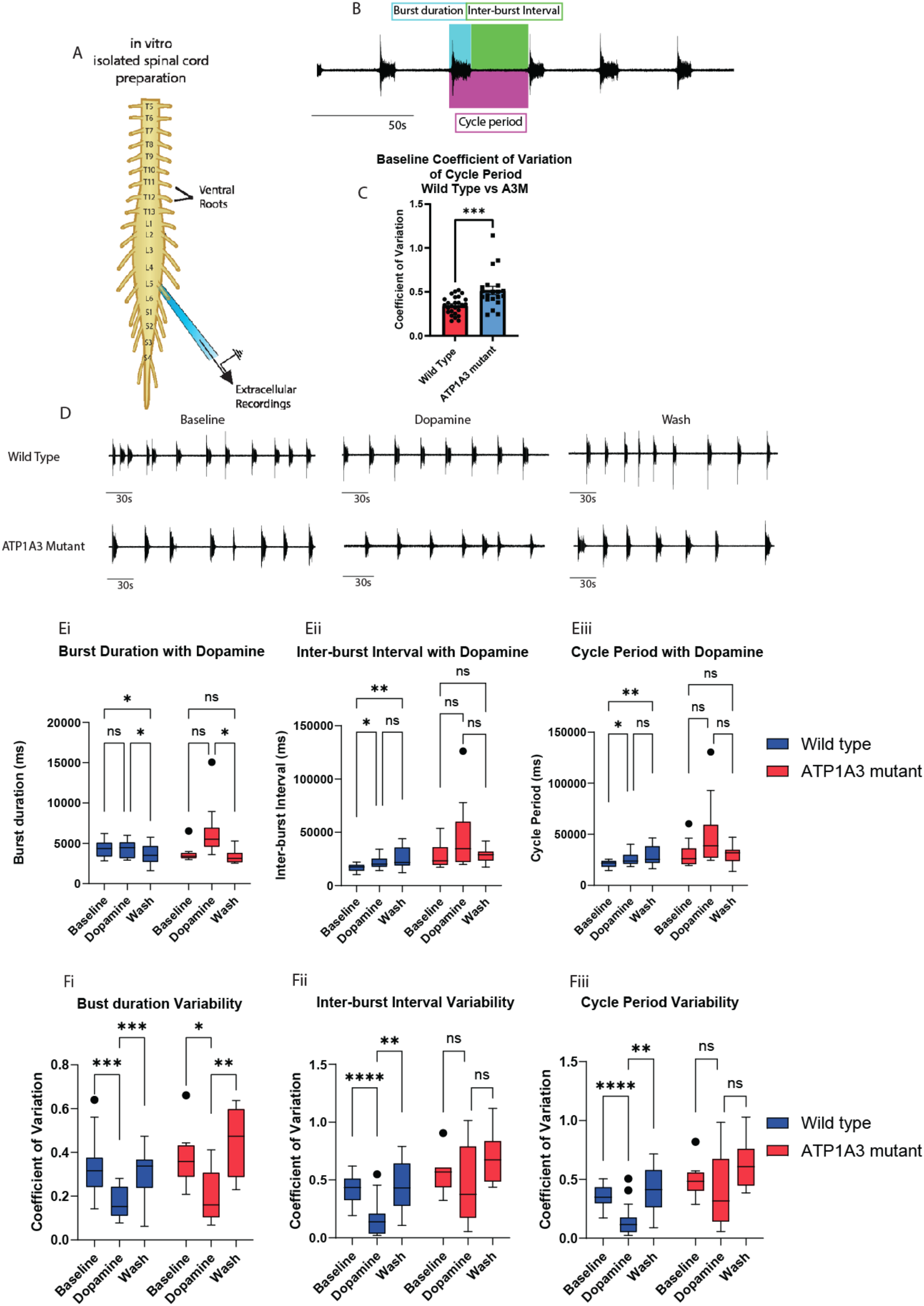
Dopaminergic modulation of spinal locomotor circuitry stabilises rhythmic output in wild-type preparations but not ATP1A3 mutants. **A)** Diagram of the *in vitro* extracellular ventral root recordings utilised. **B)** Example trace of disinhibited rhythm output with labelled burst duration, inter-burst interval, and cycle period measures of the rhythm. **C)** Comparison of baseline variability of cycle period between all wild type and all ATP1A3 mutant preparations recorded. **D)** Example traces of the rhythmic output during a variety of conditions; both wild type and ATP1A3 mutant, and either at baseline, in the presence of dopamine, or in the washout period following. **E)** Comparison (by mixed-effect model with multiple comparisons) of how the measures of the rhythm are affected by the addition of dopamine in wild type (n=16) and ATP1A3 mutant (n=10) mouse tissue; **Ei)** Burst duration (Fixed effects: Dopamine *P=*0.0003, Genetic mutation *P=*0.3211, Interaction *P=*0.0028), Eii) inter-burst interval (Fixed effects: Dopamine *P=*0.0363, Genetic mutation *P=*0.0041, Interaction *P=*0.0436), Eiii) cycle period (Fixed effects: Dopamine *P=*0.0143, Genetic mutation *P=*0.0093, Interaction *P=*0.0176). **F)** Comparisons (by mixed-effect model with multiple comparisons) of how the coefficient of variability of the measures of the rhythm are affected by the addition of dopamine in wild type (n=16) and ATP1A3 mutant (n=10) mouse tissue; **Fi)** Burst duration (Fixed effects: Dopamine *P<*0.0001, Genetic mutation *P=*0.0251, Interaction *P=*0.1174), **Fii)** inter-burst interval (Fixed effects: Dopamine *P<*0.0001, Genetic mutation *P=*0.0009, Interaction *P=*0.2018), **Fiii)** cycle period (Fixed effects: Dopamine *P<*0.0001, Genetic mutation *P=*0.0008, Interaction *P=*0.3213).

Comparisons were first made between ATP1A3 mutants and wild types prior to the addition of modulators. We examined both the mean values of the bursting parameters and the variability of these parameters, as indicated by the coefficient of variation (CV). When pooling all experiments comparing ATP1A3 mutants to wild types, the CV of the cycle period of the ATP1A3 mutants was found to be significantly higher than that of wild types (*P*=0.001; Fig. 4C), demonstrating reduced stability of the rhythm when α3 Na+/K+-ATPase function is impaired.

Next, we analysed the effects of dopamine application. In wild-type spinal cords (n = 16), and ATP1A3 mutant preparations (n = 10), dopamine failed to produce any reversable changes in the mean values of burst duration, inter-burst interval or cycle period. Whilst changes in inter-burst interval and cycle period were observed in wildtype animals after dopamine application, they persisted during drug washout and therefore may be attributable to ongoing changes in the preparation rather than direct drug effects.

We then examined the effects of dopamine on the coefficient of variation (CV) of each parameter to assess cycle-to-cycle variability. In wild-type preparations, dopamine produced a marked reduction in variability across all three measures — burst duration (from 0.335±0.127 to 0.171±0.07, *P* = 0.0003; Fig. 4Fi), inter-burst interval (from 0.423±0.113 to 0.163±0.155, *P* < 0.0001; Fig. 4Fii) and cycle period (from 0.36±0.087 to 0.149±0.139 *P* <0.0001; Fig. 4Fiii) — reflecting a stabilisation of rhythmic output that was reversed on washout. In ATP1A3 mutants, this stabilisation was disrupted: dopamine continued to stabilise burst duration (from 0.38±0.124 to 0.196±0.12, *P* = 0.0270; Fig. 4Fi), but had no effect on the variability of the inter-burst interval (*P* = 0.6463; Fig. 4Fii) or cycle period (*P* = 0.6348; Fig. 4Fiii).

### Muscarine accelerates and stabilises disinhibited rhythmic motor output via an α3 Na+/K+-ATPase-dependent mechanism

Having found that muscarine reduces the amplitude of usAHPs in INs, we asked whether there are any network effects of muscarine that also depend on α3 Na+/K+-ATPase function. Disinhibited rhythms were recorded during a baseline period, during bath application of muscarine, and during washout. Spinal cords were again obtained from wild-type and ATP1A3 mutant mice (Fig. 5A).

**Figure 5.**
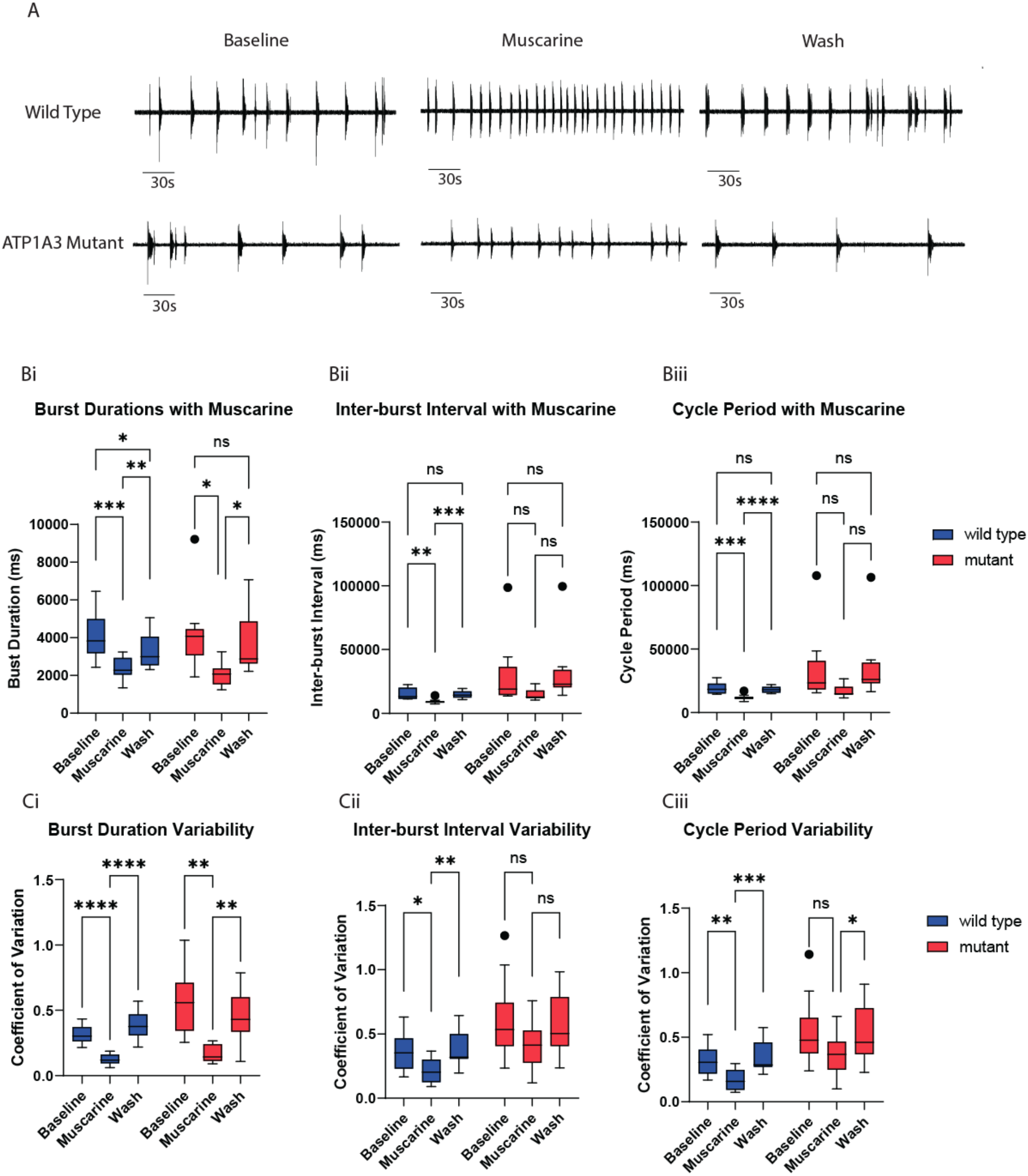
Muscarinic modulation of spinal locomotor circuitry stabilises rhythmic output in wild-type preparations but not ATP1A3 mutants. A). Example traces of the rhythmic output during a variety of conditions; both wild type and ATP1A3 mutant, and either at baseline, in the presence of muscarine, or in the washout period following. **B)** Comparison (by mixed-effect model with multiple comparisons) of how the measures of the rhythm are affected by the addition of muscarine in wild type (n=10) and ATP1A3 mutant (n=10) mouse tissue; **i)** Burst duration (Fixed effects: Muscarine *P<*0.0001, Genetic mutation *P=*0.8682, Interaction *P=*0.4624), **ii)** inter-burst interval (Fixed effects: Muscarine *P=*0.0119, Genetic mutation *P=*0.0383, Interaction *P=*0.2455), **iii)** cycle period (Fixed effects: Muscarine *P=*0.0071, Genetic mutation *P=*0.0469, Interaction *P=*0.2509). **C)** Comparisons (by mixed-effect model with multiple comparisons) of how the coefficient of variability of the measures of the rhythm are affected by the addition of muscarine in wild type (n=10) and ATP1A3 mutant (n=10) mouse tissue; **i)** Burst duration (Fixed effects: Muscarine *P<*0.0001, Genetic mutation *P=*0.0013, Interaction *P=*0.0458), **ii)** inter-burst interval (Fixed effects: Muscarine *P=*0.0210, Genetic mutation *P=*0.0029, Interaction *P=*0.8136), **iii)** cycle period (Fixed effects: Muscarine *P=*0.0076, Genetic mutation *P=*0.0019, Interaction *P=*0.8309).

In wild-type preparations (n = 10), muscarine accelerated the disinhibited rhythm evoked in isolated spinal cords, significantly reducing burst duration (from 4095±1197 to 2378±563 ms, *P* = 0.0002; Fig. 5Bi), inter-burst interval (from 15076±4475 to 9385±1809 ms, *P* = 0.005, Fig. 5Bii) and cycle period (from 19171±4424 to 11763±2191 ms, P = 0.0007; Fig. 5Biii). In ATP1A3 mutants (n = 10), muscarine significantly shortened burst duration (from 4271±1929 to 2058±590 ms, *P* = 0.0191; Fig. 5Bi), but neither inter-burst interval (*P* = 0.226; Fig. 5Bii) or cycle period (*P* = 0.1883; Fig. 5Biii) were significantly affected.

Analysis of variability of the rhythm (the coefficient of variation, CV) revealed the same pattern seen with dopamine. In wild-type preparations, muscarine significantly reduced the variability of burst duration (from 0.315±0.066 to 0.123±0.039, *P* < 0.0001; Fig. 5Ci), inter-burst interval (from 0.36±0.152 to 0.207±0.094, *P* = 0.0248; Fig. 5Cii) and cycle period (from 0.319±0.122 to 0.165±0.08, *P* = 0.0071; Fig. 5Ciii). In ATP1A3 mutants, only burst duration remained significantly stabilised (from 0.577±0.251 to 0.165±0.065, *P* = 0.0033; Fig. 5Ci), with no significant effect on the variability of the inter-burst interval (*P* = 0.3135; Fig. 5Cii) or cycle period (*P* = 0.2698; Fig. 5Ciii).

Considered together, the network level data reveal a consistent pattern of effect that is shared by both modulatory pathways, despite their differing cellular actions. In wild-type preparations, both dopamine and muscarine stabilise all three timing parameters. In ATP1A3 mutants, both neuromodulators continue to stabilise burst duration, yet the stabilisation of inter-burst interval and cycle period is abolished (*P* = 0.6463 and 0.6348 for dopamine; *P* = 0.3135 and 0.2698 for muscarine). These findings suggest that α3 Na+/K+-ATPase is a shared effector by which convergent neuromodulatory inputs can stabilise motor network timing. Notably, the pump-dependent component is confined to the intervals between bursts rather than to the burst duration itself. This is consistent with an activity-dependent current operating over a timescale of tens-of-seconds with its most detectable effect being between periods of activity rather than during the active phase.

## Discussion

Overall, our results identify α3 Na⁺/K⁺-ATPase as a point of convergence for neuromodulatory control of mammalian spinal motor circuits. We show that the pump-mediated usAHP is heterogeneously expressed across spinal INs despite widespread ATP1A3 expression, suggesting that factors beyond pump abundance determine its recruitment. Dopaminergic and muscarinic signalling differentially shaped post-discharge responses in INs, yet both pathways required α3 Na⁺/K⁺-ATPase to stabilise the timing of rhythmic motor output. These findings support a model in which α3 Na⁺/K⁺-ATPase acts as a downstream effector through which neuromodulatory systems regulate motor network stability.

### Heterogeneous display of the usAHP in spinal interneurons is not solely determined by ATP1A3 expression

Previous studies have identified α3 Na+/K+-ATPase as a dynamic regulator of neuronal output, via its shaping of post discharge firing behaviours (Hachoumi et al., 2022; Mohan et al., 2019, 2021; Sharples, 2017; Sharples et al., 2022, 2025; Sorrell, 2022; Zhang & Sillar, 2012). One marked feature of the prolonged usAHP that results from pump activity is its heterogeneity, i.e. only a proportion of spinal MNs will readily display a usAHP following periods of sustained firing (Picton et al., 2017). This heterogeneity of the usAHP in MNs may represent differential expression of α1 and α3 Na+/K+-ATPase isoforms in subtypes of MNs (Edwards et al., 2013; Picton et al., 2017). It has also been noted that this heterogeneity applies to some spinal INs (Picton et al., 2017, 2018)Here we set out to interrogate the underlying logic behind this heterogeneity of the usAHP in spinal INs within mammalian spinal motor networks.

Our primary approach was to measure the post-discharge response from mammalian spinal INs using whole-cell patch clamp recordings and then map the cell locations by their X,Y coordinates relative to the central canal. Prior research has noted spatial localisation of IN population subtypes (Bikoff et al., 2016; Chopek et al., 2018). Through examining the presence of the usAHP in this manner we aimed to uncover any spatial clustering or localisation of the usAHP which may inform its impact in spinal IN circuitry. We produced a map of IN responses between different laminae according to the presence or absence of a usAHP. The prevalence of the usAHP followed a broadly dorsal-ventral gradient with a higher proportion of usAHP displaying cells in the more dorsal laminae, and lamina X close to the central canal. Overall, 36% of recorded cells displayed a usAHP, compared to only 19% of the cells recorded in the ventral lamina VII.

Prior research (Picton et al., 2017) noted that the Pitx2-expressing V0c subpopulation of INs located near the central canal - that provide cholinergic modulatory inputs to MNs - frequently displayed the usAHP (60%), supported by a similar proportion of Pitx2-expressing V0c INs displaying positive membranous ATP1A3 immunolabelling (∼75%). This interpretation of the usAHP heterogeneity has inherent logic – i.e. populations of INs that highly express ATP1A3 would result in cells with a greater likelihood of displaying the usAHP. We therefore tested whether the display of the usAHP in INs across spinal laminae could be explained by differences in ATP1A3 expression. ATP1A3 labelling was diffuse, but displayed greater labelling around neuronal membranes as would be expected (Edwards et al., 2013; Picton et al., 2017; Sharples et al., 2025). However, our initial hypothesis was not supported as no significant differences were found in the proportion of cells expressing ATP1A3 or in the intensity of labelling between the different laminae. These findings indicate that ATP1A3 expression alone is insufficient to explain the heterogeneous distribution of the usAHP between laminae across whole populations of spinal INs.

We also addressed whether physiological, rather than anatomical, subtyping of INs might reveal a correlation with the presence or absence of the usAHP. Of the various intrinsic properties studied, we identified cells which displayed the usAHP also presented with smaller and longer mAHPs. However, overall, the INs displaying a usAHP were largely indistinguishable from those lacking a usAHP on the basis of their intrinsic electrophysiological properties. Therefore, neither ATP1A3 abundance nor broad physiological phenotype readily predicts usAHP expression across spinal cord INs. It is speculated that additional factors, such as interactions with regulatory proteins, or differences in intracellular signalling pathways, may determine the display of the usAHP across diverse populations of spinal INs.

### Dopaminergic and muscarinic modulation reduce post-discharge hyperpolarisations in spinal interneurons

As neither the baseline expression of ATP1A3 nor basic electrophysiological properties in spinal INs appear to clearly determine whether the usAHP is displayed, we next hypothesised that neuromodulatory signalling may be a contributing factor. Previous literature has noted that the usAHP is sensitive to neuromodulatory tone in mammals, with enhancement of the usAHP observed in response to dopamine in spinal MNs (Picton et al., 2017) and inhibition of the usAHP observed in response to muscarinic modulation in hippocampal neurons (Mohan et al., 2019, 2021). Additionally, other modulators such as serotonin and nitric oxide have been shown to shape α3 Na+/K+-ATPase activity in spinal neurons of *Xenopus* tadpoles (Hachoumi et al., 2022). Na+/K+-ATPase activity has also been demonstrated to be sensitive to modulation directly impacting AHP in various neuronal systems of *Hirudo medicinalis* leeches, including central pattern generators (Ellingson et al., 2021; Kueh et al., 2016; Scuri et al., 2007; Tobin & Calabrese, 2005).

We set out to investigate how two neuromodulatory systems, dopaminergic and muscarinic, impact the post-discharge polarisation of spinal INs. For the purposes of this analysis, we included all INs, including those that did not initially respond with a usAHP, and we termed the activity after high frequency stimulation the “post-discharge polarisation” (PDP). This approach was chosen because in cells that do not display a clear usAHP, α3 pumps may still be active following the high frequency stimulus used to elicit the usAHP. This possibility is supported by our immunohistochemical findings which demonstrated diffuse and widespread expression of ATP1A3 across spinal INs. Furthermore, existing literature on neuromodulation of the usAHP and the α3 Na+/K+-ATPase has shown that usAHPs can be masked by competing conductances, such as I_h_, which oppose the pump current (Picton et al., 2018; Zhang et al., 2015; Zhang & Sillar., 2012). It is therefore possible that neuromodulation may impact PDPs through mechanisms unrelated to the pump itself.

We examined the PDP responses and other intrinsic properties of spinal INs in lamina VII before and after the addition of either dopamine or muscarine. Our findings highlighted a curious similarity in the overall impact of both modulators on PDPs in spinal INs, despite a difference in the underlying mechanism; the addition of either modulator reduced PDPs toward either a shorter or flatter response. Dopamine reduced the duration of the PDP response without significant impact on PDP amplitude, while muscarine reduced the amplitude of the PDP response without significant impact on PDP duration.

Given that the reduction in PDP amplitude induced by muscarine was accompanied by a significant drop in input resistance and spike threshold, whilst PDP duration was unchanged, muscarinic modulation of the PDP may reflect indirect actions rather than direct effects on α3 Na+/K+-ATPase activity.

The truncation of the PDP due to dopaminergic modulation in INs represents a marked difference from existing literature on the impact of dopaminergic modulation in spinal MNs where dopamine prolonged usAHPs (Picton et al., 2017). Consequently, dopamine appears to reduce the impact of usAHPs in spinal INs but enhance its impact on MN output. This may have the net effect of preventing the usAHP from interrupting rhythm generation in INs, while allowing for activity dependent responses to high frequency input in MNs. Importantly both modulators have a specific action of reducing the usAHP in spinal INs despite their action through different receptor systems.

### The α3 Na+/K+-ATPase stabilises motor rhythms and is a target of neuromodulators that regulate network stability

In order to study spinal motor network output in the presence and absence of dopaminergic and muscarinic modulation we utilised extracellular ventral root recordings from isolated mammalian lumbar spinal cords. Combined with pharmacologically-evoked rhythmic activity, this allowed for direct measurement of the impact of the addition of the neuromodulators to lumbar network output. Additionally, we utilised a mutant mouse model (Akkuratov et al., 2025) harbouring a mutation in the ATP1A3 gene, which produces an approximately 50% reduction in α3 Na+/K+-ATPase function, to examine the extent to which neuromodulatory effects on network function are dependent on, and potentially mediated by, α3 Na+/K+-ATPase.

The pharmacologically-evoked rhythm evoked was the slow, disinhibited rhythm (Beato & Nistri, 1999; Bracci et al., 1996; Cowley & Schmidt, 1995; Streit et al., 2001) that arises from the addition of picrotoxin and strychnine to block GABAergic and glycinergic signalling. This disinhibited rhythm is characterised by long-duration, high-amplitude bursts of activity, separated by prolonged silent inter-burst periods (Beato & Nistri, 1999; Bracci et al., 1996). This rhythm was selected over more commonly used rhythms such as fictive locomotion for two reasons. Firstly, this rhythm’s prolonged high amplitude activity followed by prolonged silence mirrors the type of activity pattern that might induce and in turn result from activation of the usAHP. Secondly, and most importantly, other pharmacologically-evoked rhythms, such as fictive locomotion, commonly use neuromodulators – often including dopamine – for their exogenous stimulus (Cazalets et al., 1992, 1995; Jiang et al., 1999; Whelan et al., 2000). The inclusion of additional neuromodulators would have been inappropriate for our study, where we aimed to investigate the effects of specific neuromodulatory pathways. It should be noted, however, that a limitation associated with use of the disinhibited rhythm is that we cannot assess the impact of the α3 Na+/K+-ATPase mediated usAHP on inhibitory GABAergic or glycinergic neuronal signalling pathways.

The results of our study reveal various impacts of the selected neuromodulators on network output, some of which are significantly impacted in ATP1A3 mutants. Firstly, in both wild types and ATP1A3 mutants, dopamine had no impact on any measure of the basic timing of the rhythm. Previous reports on the disinhibited rhythm in similar preparations have suggested the addition of dopamine would reduce cycle period and increase burst frequency (Christie & Whelan, 2005); however, this was not replicated by our findings which may relate to differences in the ages of the animals studied, P0-2 compared to our P0-7. In contrast, muscarine significantly reduced burst duration, inter-burst interval, and cycle-period in wild types, leading to an overall increase in the frequency of the rhythm. Interestingly, in the ATP1A3 mutant tissue the addition of muscarine only significantly reduced burst duration, while inter-burst interval and the overall cycle period were not significantly impacted. This may reflect an impairment in the adaptability of the silent, inter-burst periods, specifically due to reduced α3 Na+/K+-ATPase function. Consistent with our findings, previous studies have suggested that Na+/K+ATPase activity plays a specific role in regulating the inter-burst interval during evoked episodic activity (Ellingson et al., 2021; Kueh et al., 2016; Sharples et al., 2022).

Further analysis focussed on the effect of the neuromodulators and the ATP1A3 mutation on the variability of the rhythm. We observed that both modulators impacted every measure of variability of the motor rhythm in wild types, but that their effects were significantly attenuated in the ATP1A3 mutants. We therefore conclude that dopaminergic and muscarinic neuromodulatory pathways exert a stabilising effect on rhythmic motor circuits via mechanisms that converge on α3 Na+/K+-ATPase. A similar stabilising effect of dopamine on rhythmic motor network output has been demonstrated in similar preparations utilising different methods to evoke motor rhythms (Sharples et al., 2015).

Our results highlight a specific role for the α3 Na+/K+-ATPase in motor circuit stabilisation, linked to multiple neuromodulatory signalling pathways. The α3 Na+/K+-ATPase functions as an activity-dependent regulator, integrating past spiking activity and reducing the probability of future spiking activity via the usAHP. During rhythmic output this dynamic mechanism contributes to the stabilisation of network activity. This is most readily apparent in the measures of inter-burst interval, when the usAHP is likely to be most active. Reinforcing this is the finding that the cycle-period at baseline, before the addition of modulators, is more variable in preparations from mutant mice compared to wild types. This is likely due to impairment of the dynamic, stabilising effect of α3 Na+/K+-ATPase during rhythmic network activity. Together, these data implicate the α3 Na+/K+-ATPase as a mediator of neuromodulatory signalling that stabilises motor output in a flexible manner.

## Additional Information

Contributions: Study Conception and Design: SN, SAS, GBM; Data acquisition and analysis: SN, MH; Preparation of Figures: SN; First draft and revision of manuscript: SN, MB, SAS, GBM; All authors approved the final version of the manuscript.

Funding: This work was not supported by sources of funding.

Competing Interests: None of the authors have any conflicts of interests to declare.

Data Availability Statement: The research data supporting this publication will be made freely available in an open access data repository following acceptance to a peer-reviewed journal.

## Acknowledgements

N/A

## Generative AI Statement

During the preparation of this manuscript, the authors used Claude Opus 4.8 to assist with improving the clarity, grammar, and readability of text originally written by the authors. These tools were used solely for language editing and were not used to generate scientific content, interpret or analyse data, or develop the study’s conclusions. All AI-assisted revisions were carefully reviewed, verified, and, where necessary, modified by the authors. The authors take full responsibility for the final content of the manuscript and are accountable for its accuracy and integrity.

